# Genome-wide Association Studies for Categorical Traits

**DOI:** 10.64898/2026.12.06.771649

**Authors:** Chin-Sheng Teng, Guilin Chen, Cheng Liu, Lilin Yin, Shuhong Zhao, Zhe Zhang, Qishan Wang, Xiaolei Liu, Shizhong Xu

**Affiliations:** Department of Statistics, University of California, Riverside, CA 92521, USA; College of Animal Science and Technology, Huazhong Agricultural University (HZAU), Wuhan, China; Department of Animal Science, College of Animal Sciences, Zhejiang University, Hangzhou 310058, China; Department of Botany and Plant Sciences, University of California, Riverside, CA 92521, USA

**Keywords:** Generalized linear mixed model, Nominal data, Ordinal data, Pseudo response variable, Restricted maximum likelihood method

## Abstract

Genome-wide association studies (GWAS) have primarily focused on continuous and binary traits, whereas many phenotypes of interest in human, plant, and animal studies are categorical in nature, including nominal clusters and ordinal scores. Accounting for sample relatedness through a genomic relationship matrix (GRM) is essential in GWAS settings, yet extending generalized linear mixed model (GLMM) association methods to categorical traits is computationally challenging. Existing methods are largely restricted to binary traits or a limited ordinal models. To our knowledge, no current GWAS methods provide GLMM support for nominal and ordinal traits while controlling genetic relatedness through a GRM. We present the first GWAS method for categorical traits with GLMM that accommodates both nominal and ordinal outcomes with polygenic background control. Using a pseudo response approach, we first develop an exact association test for nominal and ordinal traits and then propose several computationally efficient approximations that avoid repeatedly fitting the full model for each scanned marker. Simulation studies show that the approximate methods produce results similar to the exact method but require substantially reduced computational time. Applications to real rice and human data illustrate the practical utility of the proposed methods for categorical trait GWAS. The methods are implemented with an R package named CatGWAS, providing a practical and extensible tool for categorical trait association analysis in structured populations.

## 1 Introduction

Genome-wide association studies (GWAS) have become a powerful tool for identifying genetic variants associated with complex traits in humans, animals, and plants (Uffelmann et al., 2021; Visscher et al., 2017). Most methodological developments in GWAS have focused on quantitative traits and occasionally binary traits, for which linear mixed models (LMM) and generalized linear mixed models (GLMM) have been widely used to control population structure, family association, and cryptic relatedness (Yang et al., 2011; Yang et al., 2014).

However, some phenotypes of biological, clinical, and agricultural interest are not naturally continuous and binary. Instead, they may be recorded as categorical traits, including ordinal and nominal outcomes. Ordinal traits are measured with more than two ordered categories, such as disease severity scores. Nominal traits are measured with more than two unordered categories, such as disease subtypes, blood groups and so on. Both ordinal and nominal traits are described by the multinomial distribution, and thus, they are often more informatively called multinomial traits in statistics. Since multinomial distribution belongs to the exponential distribution family, these two traits can be analyzed with GLMM.

All traits from the exponential family can be analyzed with GLMM. Multinomial traits are just a subset of these traits. Although GLM is robust enough to analyze these non-normal traits, when they are studied with GWAS, cryptic relatedness must be considered in order to properly control the type 1 error for association tests (Yu et al., 2006). A genomic relationship matrix (GRM) calculated from genome-wide markers (VanRaden, 2008; Xu, 2013) is used in GLMM to capture the random polygenic effects. Therefore, GLMM is the fundamental tool for GWAS of non-normal traits. A trait analyzed by GLMM must come from the exponential family, where the expectation and variance are clearly defined. In addition, the expectation must be defined by a differentiable function of a linear predictor, which is described by a linear mixed model. The inverse of that function is called the link function. For most non-normal traits, one observation is associated with one expectation and thus one linear predictor. Take the Poisson trait for example, each observed data point, *y* _*j*_ ∈{0,1, 2,⋯} , is associated with one expectation, E(*y* _*j*_) = *µ* _*j*_ and one variance var(*y* _*j*_) = *µ* _*j*_. The differentiable function of a linear predictor is *µ* _*j*_ = exp(*η* _*j*_) where *η* _*j*_ = *X* _*j*_ *β + Z* _*j*_*γ* is the linear predictor. The link function is the inverse of exponential, i.e., the log link, *η* _*j*_ = log(*µ* _*j*_). The beauty of GLMM is that once the link function is determined, all traits are analyzed with the same formulation. Since the linear predictor include both the fixed effects (*β*) and random effects (*γ*) while the latter are not parameters but unknown variables assumed to be multivariate normal. The likelihood function must be a marginal likelihood function where the random effects are integrated out. Except for normally distributed *y*_*j*_ , none of the other distributed traits have explicit marginal likelihood functions. Therefore, GLMM is computationally more challenging than both GLM and LMM. This is the very reason that GWAS under the GLMM framework are not well studied, especially the random effects are captured by a covariance structure with the same dimension as the sample size.

There are four commonly used methods to define the marginal likelihood function and to solve the maximum likelihood solutions of variance parameters. (1) The quadrature method is a numerical multiple integration method (Pinheiro & Bates, 1995), which can only solve a GLMM model that is divided by multiple independent small groups of observations. Since the covariance structure of GLMM in GWAS has a dimension of *n* × *n* and cannot be partitioned into independent small groups, the quadrature method does not apply to GWAS. (2) The Markov chain Monte Carlo (MCMC) method (Zeger & Karim, 1991) is another numerical integration method via a Monte Carlo sampling technique. Although this method is a numerical approximation, when the Markov chain is sufficiently long, the approximation can asymptotically reach the exact marginal likelihood. Since GWAS requires scanning of the entire genome that may include millions of markers, the MCMC method is computationally infeasible for GWAS. (3) The Laplace approximation method (Breslow & Clayton, 1993) is a potential method for GWAS. However, it is still challenging when the entire genome is scanned for association tests. (4) The pseudo likelihood method (Wolfinger & O’connell, 1993) is another approximate method with a computational speed fast enough to scan the entire genome. Tang et al. (2026) applied the pseudo likelihood method to GWAS, scanning the entire genome at reasonable speed for non-normal traits with a single linear predictor, such as binary, binomial and Poisson traits (Tang et al., 2026). They named the method the pseudo response generalized linear mixed model (PSR-GLMM), because the pseudo response variable is generated from the null model and then treated as an “observed quantitative trait” so that the genome can be scanned with a conventional LMM. The approach extends readily to other single linear predictor traits, e.g., those with Beta, Gamma or geometric distributions, but extension to ordinal and nominal traits is not trivial.

Multinomial traits are fundamentally different from the aforementioned traits in that both ordinal and nominal traits involve *C* expectations and *C* −1 linear predictors per data point. The derivatives of the expectations with respect to the linear predictors is an *C* ×(*C* −1) matrix, which is not invertible and the inverse matrix is required to create the pseudo response variables.

Another challenge is the increased dimension of the data. The *C* −1 pseudo response variables are equivalent to *C* −1 traits, and thus the data dimension has been increased from *n* to *n*(*C* −1). If the original sample size is very large and the number of categories is also large, the computational time to scan the genome can be extremely long. The pseudo response algorithm applied to non-normal traits is perhaps the only choice for multinomial traits GWAS. The main goal of the study is to develop the pseudo response GLMM for multinomial traits and propose several approximate but fast algorithms to implement the GLMM for multinomial trait GWAS.

## 2 Methods

### 2.1 Ordinal data

Suppose that the phenotype of a trait collected from individual *j* for *j* = 1, … , *n* is measured by an ordinal variable denoted by *S* _*j*_ = 1, … ,*C* , where *n* is the sample size and *C* is the number of ordered categories. Let *y* _*j*_ = {*y*_*jk*_}, ∀*k* = 1, … , *C* , be a *C* ×1 vector to indicate the phenotype of individual *j*. The *k*th element of *y*_*j*_ is defined as

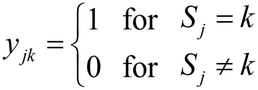

An ordinal trait with *C* categories is modeled using *C* −1 linear predictors per individual. The linear predictor for individual *j* at category *k* is

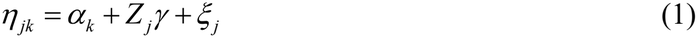

where *α*_*k*_ is the *k*th intercept (threshold), *Z* _*j*_ is the additively coded genotype for the marker under study, *γ* is the additive marker effect, and *ξ* _*j*_ is the polygenic effect for the *j*th individual. The polygenic effects are assumed to follow a multivariate normal distribution, 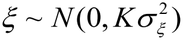, where *K* is an *n* × *n* marker-inferred kinship matrix and 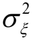 is the polygenic variance. This random effect captures background genetic similarity among individuals, allowing marker-trait association to be tested after accounting for genome-wide polygenic effects. Because the model contains both the fixed marker effects and the random polygenic effects, it is a GLMM. The expectation of *y*_*jk*_ is

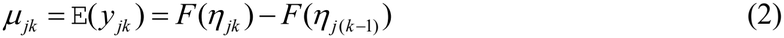

where *F* (*η* _*jk*_) is a cumulative distribution function of the linear predictor *η* _*jk*_ with boundary values *F*(*η* _*j*0_) = 0 and *F*(*η* _*jC*_) = 1. The standard logistic and normal distribution functions (McCullagh, 1980) are often chosen, although t-distribution has also been used (Liu, 2004). When *F* (*η* _*jk*_) = Φ(*η* _*jk*_) is the standardized cumulative normal distribution function, the inverse of this function is called the cumulative probit link function. The relationship between the expectations of the categories and the thresholds along with the underlying liability scale is sketched in **Supplementary Fig. 1**. When the logistic function is chosen to describe the expectation of a category, we have 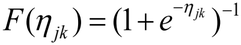. The inverse of this function is called the cumulative logit link function. If *F* (*η* _*jk*_) is the *t* distribution, the corresponding link function is called the robit link function (Liu, 2004).

**Figure 1.**
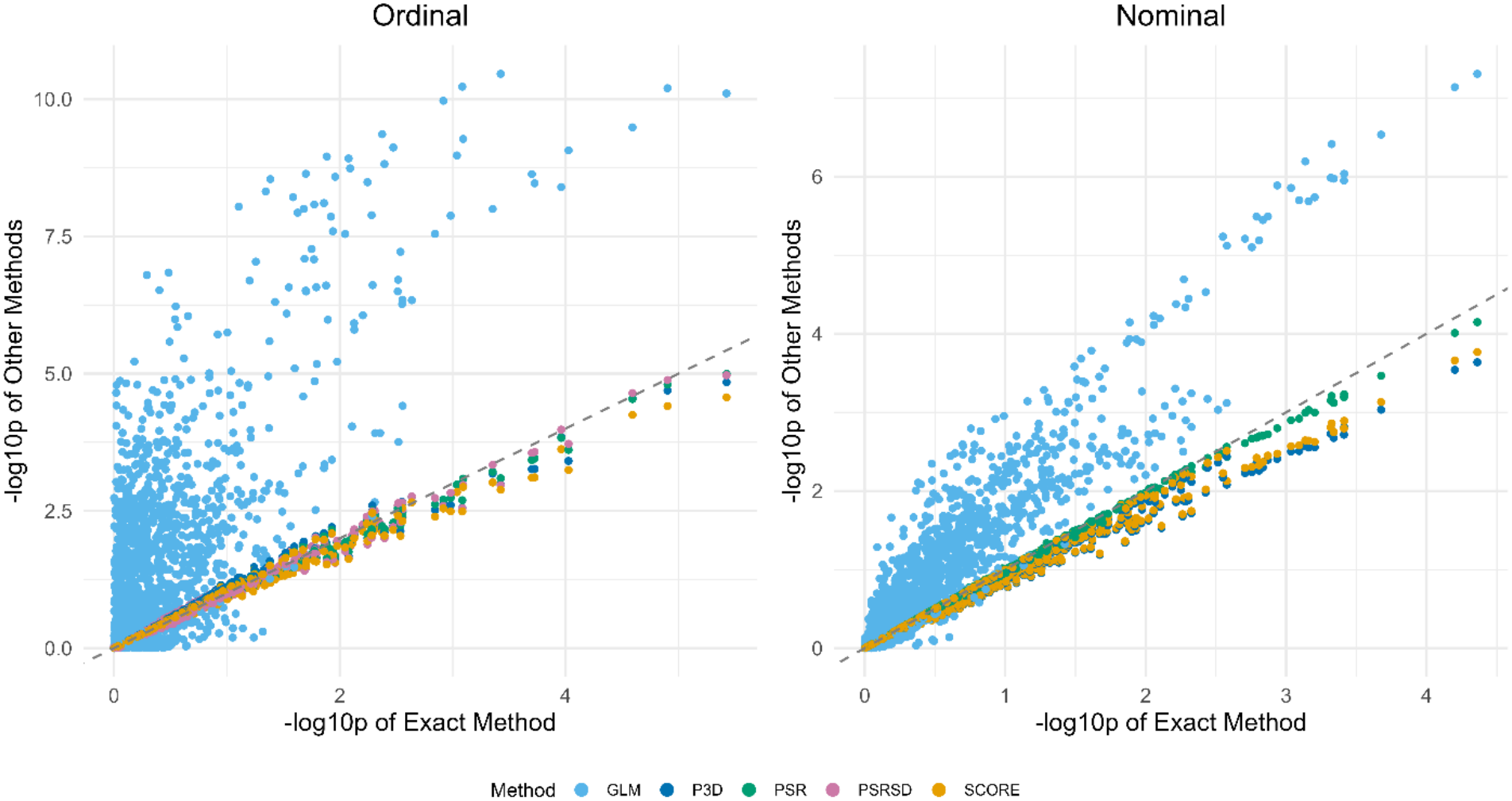
Comparison between the exact method and the approximate methods for genome scanning. Marker-level association p-values from each method were compared with those from the exact method using the −log_10_(*p*) scale for ordinal and nominal traits. Points near the diagonal indicate agreement with the exact method. The PSR-SD method was evaluated only for ordinal traits.

The key feature of the ordinal model is that a single marker effect *γ* is shared across all linear predictors. This reflects the assumption that the marker shifts the underlying liability scale. Therefore, the ordinal marker association test is a one-degree-of-freedom test of *H*_0_: *γ* = 0. In the data analyses reported in this study, we used the cumulative probit link for ordinal traits, while the cumulative logit link was also implemented in the software as an alternative ordinal link function.

### 2.2 Nominal data

For nominal traits, the phenotypic categories have no natural ordering. The phenotype of a nominal trait is defined the same way as that defined for an ordinal trait. The phenotype of individual *j* is again represented by a *C* ×1 indicator vector. The *k*th element of *y*_*j*_ is defined as

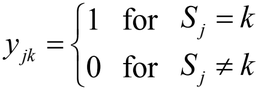

We use a generalized logit model to define the link function with category *C* as the reference baseline category. The *k*th linear predictor (*k* = 1,…*C* −1) is

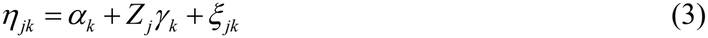

where *α*_*k*_ is the intercept for category *k* , *Z* _*j*_ is the additively coded genotype for the marker under study, *γ* _*k*_ is the marker effect for category *k* relative to the baseline category, and *ξ* _*jk*_ is the category specific polygenic effect for individual *j*. The expectation that individual *j* belongs to category *k* is

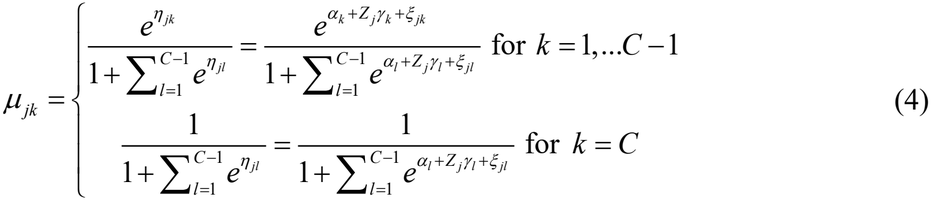

Unlike the ordinal model, which has one shared marker effect, the nominal model has *C* −1 marker effects for each marker. In addition, we also have multiple polygenic effects per individual, i.e., one polygenic effect per linear predictor. This connection allows the nominal model to borrow ideas from multivariate linear mixed model GWAS, including joint marker testing and covariance structural control of polygenic background effects (Teng et al., 2026).

### 2.3 Pseudo response linearization

The maximum likelihood estimation of generalized linear models using iteratively reweighted least squares has been described in detail by Xu (Xu, 2012). In this study, we use a pseudo response algorithm to extend this idea to categorical data mixed models with random polygenic effects. The main purpose of the pseudo response algorithm is to transform the categorical observational scales into the linear predictor scales, which can be analyzed using the conventional linear mixed model machinery. For both ordinal and nominal traits, let *µ* _*j*_ = E(*y* _*j*_) = {*µ* _*jk*_} be a *C* ×1 vector of the expectations of *y*_*j*_. The variance matrix of *y*_*j*_ is

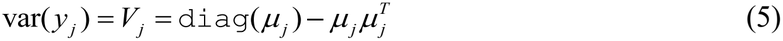

We need the inverse of this variance matrix later. Since the inverse does not exist, we use a generalized inverse 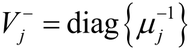. One can verify that 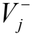 is indeed a generalized inverse of *V*_*j*_ by showing 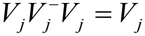 (see **Supplementary Note 1**). The parameter vector is denoted by *θ* = {*α* ,*γ*} , where *α* is a vector of nuisance parameters and *γ* is a vector of the genetic effects to be estimated and tested.

Creating the pseudo response variables requires the partial derivatives of *µ* _*j*_ with respect to *η*_*j*_ , which is a *C* × (*C* −1) matrix denoted by Δ_*j*_ = *∂µ*_*j*_ / *∂η*_*j*_. This derivative matrix describes how the fitted category probabilities change with respect to changes in the linear predictors. In the ordinal model, Δ_*j*_ takes the general form:

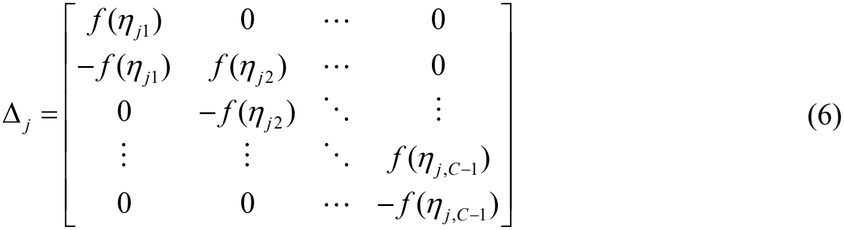

Where *f* (·) = *F* ′(·) is the probability density function corresponding to the chosen link function. For the cumulative probit link, *f* (·) = *ϕ*(·) is the standard normal density function. For the cumulative logit model, 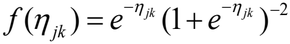 is the standard logistic density function. The sparse structure of Δ_*j*_ arises because each cumulative predictor only affects the two adjacent category probabilities.

In the nominal model, Δ_*j*_ is determined by the generalized logit link. Let 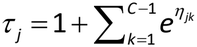. The general formula for an element of matrix Δ_*j*_ of the generalized logit link is

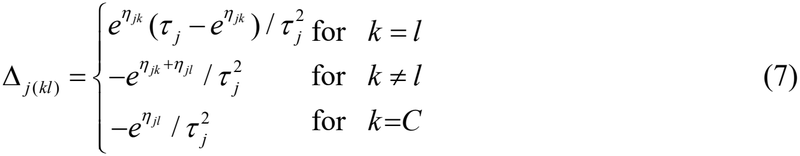

for *k* = 1, ⋯, *C* and *l* = 1, ⋯, *C* −1.

Since the inverse of Δ_*j*_ does not exist for an *C* ×(*C* −1) matrix, a generalized inverse of Δ_*j*_ is used instead,

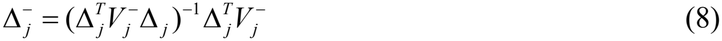

Let 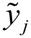 be vector of underlying trait values in the linear scale that follows normal distribution. Given some initial parameter values, we can evaluate the linear predictors 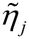 and the expectation of the trait in the categorical scale 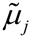. The pseudo-response variable (a vector) for individual *j* is then defined as

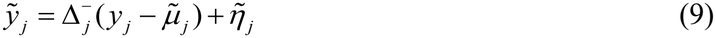

The pseudo-response is a (*C* −1) ×1 vector, matching the number of linear predictors per individual.

After the pseudo-response is constructed, the working linear model differs slightly between ordinal and nominal traits. For the ordinal model, the pseudo-response for individual *j* can be written as

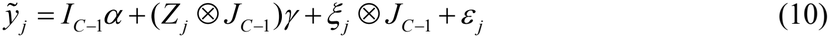

where ⊗ denotes Kronecker matrix product, *I*_*C* −1_ is an (*C* −1) ×(*C* −1) identity matrix, *J*_*C* −1_ is a column vector of unity, *ε*_*j*_ is the residual vector. In the ordinal model, the marker effect *γ* and the polygenic effect *ξ*_*j*_ are both scalars. Therefore, the same marker effect and the same polygenic effect are shared across all *C* −1 predictors. Considering all individuals of the population simultaneously, we have,

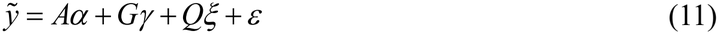

where *A* ∈ ℝ^*n*(*C* −1)×(*C* −1)^ , *G* ∈ ℝ^*n*(*C* −1)×1^ , and *Q* ∈ ℝ^*n*(*C* −1)×*n*^ represent vertical concatenations of all individual-wise matrices, i.e.,

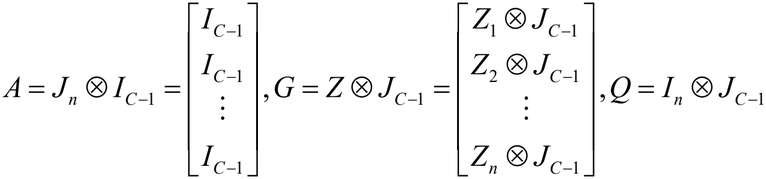

The residual covariance is structured as a block diagonal matrix var(*ε*) = *R* = diag(*R*_1_, *R*_2_ ,…, *R*_*n*_), where the residual covariance matrix for individual *j* is calculated analytically as

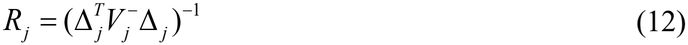

The expectation of the pseudo response variable is 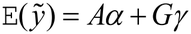 and the variance is

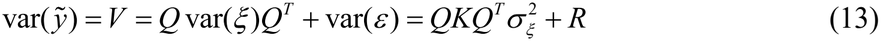

For the nominal model, the pseudo-response for individual *j* is

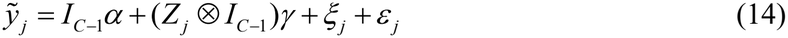

where both the marker effects *γ* and the polygenic effects *ξ*_*j*_ are (*C* −1) ×1 vectors. The population model for all individuals is

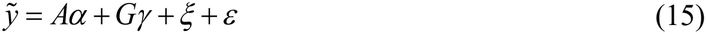

where

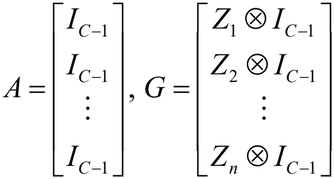

The expectation of 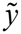 is 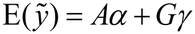 and the variance is

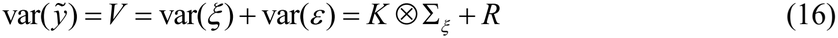

where 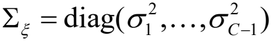 is a (*C* −1) ×(*C* −1) diagonal matrix holding the *C* −1 polygenic variances, one for each linear predictor.

Worked examples for ordinal and nominal traits with *n* = 3 individuals and *C* = 3 categories are provided in **Supplementary Note 2** to illustrate the construction of the stacked design matrices, pseudo-response vector, residual covariance matrix, and marginal variance matrix. After the pseudo-response is constructed, both ordinal and nominal categorical models can be expressed as working linear mixed models. However, the pseudo-response and its residual covariance matrix depend on the current parameter values, so the model fitting is an iterative process.

### 2.4 Parameter estimation (the exact method)

To estimate parameters under the categorical data mixed model, we employ a doubly iterative algorithm that alternates back and forth between two optimization layers until the outer iterations achieve convergence. Conditional on this variance component, the inner loop uses an iterative best linear unbiased prediction (IBLUP) algorithm to update the pseudo response variable (*ỹ*), the residual covariance matrix (*R*), and the fixed and random effects. The outer loop utilizes a Newton-Raphson ridge algorithm to search for the restricted maximum likelihood (REML) estimate of the polygenic variance component. **Supplementary Fig. 2** shows the structural flowchart of this nested algorithm.

**Figure 2.**
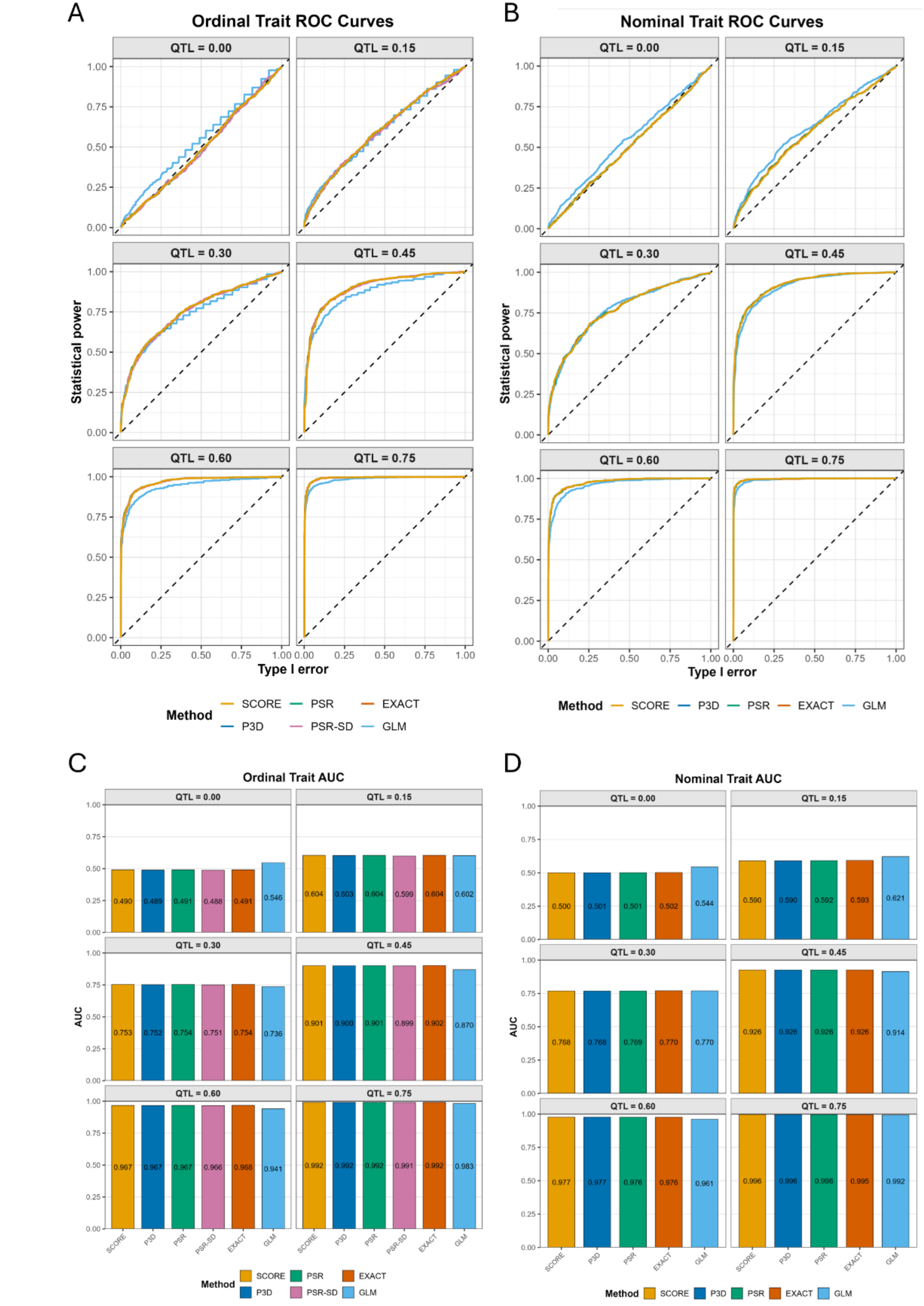
Detection performance of categorical GWAS methods under different QTL effect sizes. ROC curves and AUC values summarize the ability of each method to distinguish the simulated QTL marker from the null marker. Panels A and B show ROC curves for ordinal and nominal traits, respectively, and panels C and D show the corresponding AUC values. PSR-SD was evaluated only for ordinal traits.

Let us define the fixed effect parameters by *θ* =[*α* ^*T*^ *γ* ^*T*^]^*T*^ and the design matrix of the fixed effects by *W* = [*A G*], which is the horizontal concatenation of the two matrices. The linear mixed model for the pseudo response variable for ordinal traits can be written as

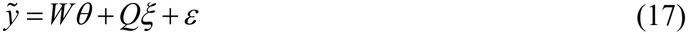

The variance of the pseudo response is still 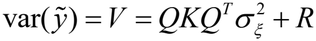. The initialized or updated variance component is used in the IBLUP inner loop. At iteration *t* , the current linear predictor *η* ^(*t*)^ is used to update the pseudo-response 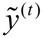 and residual covariance matrix *R*^(*t*)^. Given 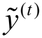 and *R*^(*t*)^ , the fixed effects are updated by BLUE,

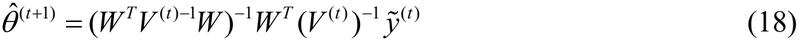

The polygenic effects are updated by BLUP

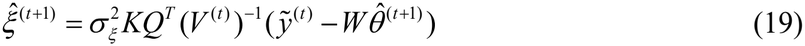

The linear predictor is then updated as

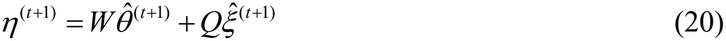

These steps are repeated until the pseudo response variables or linear predictors converge at a pre-defined convergence criterion. For nominal traits, the same procedure is applied after stacking the pseudo-responses for the *C* −1 non-baseline categories, where the marker effect *γ* contains *C* −1 effects.

The outer REML loop updates only the polygenic variance component. After the inner loop converges, the restricted log likelihood function is

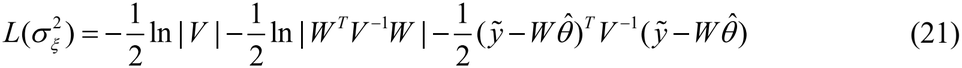

where 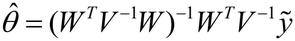. The Newton-Raphson ridge algorithm is used to search for the REML estimate of the variance component 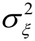 for the ordinal traits and 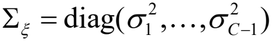 for the nominal traits.

The exact method (EXACT) runs the full doubly iterative algorithm independently for every marker: both the pseudo-response and the polygenic variance are re-estimated at each of the *m* markers. This is the gold standard against which all approximate scanning strategies are benchmarked. Because its per-marker cost includes a full REML outer loop and IBLUP inner loop, the exact method is computationally prohibitive for whole-genome scans and can be used for validation or fine-mapping of a small number of candidate loci. The null hypothesis is *H*_0_ : *γ* = 0 , i.e., the true marker effect is zero. We first explicitly write the estimated marker effect as 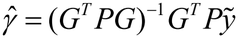 and the variance of the estimate is 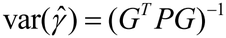, where *P* = *V* ^−1^ −*V* ^−1^*A*(*A*^*T*^*V* ^−1^*A*)^−1^ *A*^*T*^*V* ^−1^ is the annihilator matrix used to remove the nuisance parameters. The Wald test is

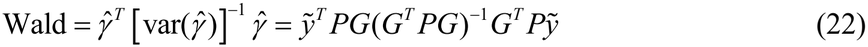

For ordinal traits, *γ* is a scalar, so the Wald statistic follows a Chi-square distribution with *q* = 1 degrees of freedom. For nominal traits, *γ* contains *C* −1 category-specific marker effects, so the joint Wald statistic follows a 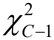 distribution with *q* = *C* −1 degrees of freedom.

### 2.5 Scanning the genome for associated markers

The doubly iterative algorithm is computationally very costly when we scan the entire genome for association because the algorithm will be implemented for each marker of the genome. Such a method is called the exact method. To make genome scanning realistically applicable, we propose several alternative methods, summarized in **Table 1**.

**Table 1.** Comparison of features for different methods of genomic scanning.

| **Method** | **Null model** | **PSR per marker** | **Variance per marker** |
|---|---|---|---|
| EXACT | No | Yes | Yes |
| GLM | No | Yes | NA |
| P3D | Yes | Yes | No |
| PSR | Yes | No | Yes |
| PSR-SD<sup>1</sup> | Yes | No | Yes |
| SCORE | Yes | No | No |

<sup>1</sup>PSR-SD is only available for ordinal traits.

#### 2.5.1 Generalized linear model without polygenic background control

The generalized linear model (GLM) approach analyzes each marker as a fixed effect without including the polygenic random effect. Because the polygenic effect is omitted, this approach does not control relatedness or population structure through the genomic relationship matrix. Therefore, the GLM method serves as a fixed-effect baseline for comparison with the mixed-model scanning methods.

#### 2.5.2 The pseudo response algorithm (PSR)

The pseudo-response method (PSR) reduces the computational cost of genome scanning by constructing the pseudo-response only once under the null model, in which no marker effect is included. Once we have 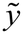 from the null model, we treat it as a usual quantitative trait and fit it with the conventional linear mixed model to estimate and test the marker effect. The polygenic variance component is still re-estimated under each marker model with REML. The marker effect is then estimated and tested using the standard mixed model equations.

For ordinal traits, PSR can be further accelerated using spectral decomposition (SD), denoted by PSR-SD. Because the residual covariance matrix *R*_*j*_ varies across individuals, standard eigen-decomposition cannot be directly applied to the kinship matrix, we overcame this by first performing a Cholesky decomposition on *R*^−1^ to transform the working model, followed by eigen-decomposition of the transformed kinship matrix. This completely diagonalizes the transformed marginal covariance matrix, enabling rapid evaluation of its inverse and determinant during per-marker REML iterations. However, PSR-SD cannot be used for nominal traits because individual specific residual matrices *R*_*j*_ in nominal models lack a Kronecker product structure, preventing the transformation matrix from commuting with *K* ⊗ Σ_*ξ*_. Detailed mathematical derivations for PSR-SD are provided in **Supplementary Note 3**.

#### 2.5.3 Score test (SCORE)

The score test evaluates marker association using parameters estimated only from the null model, completely bypassing per-marker re-estimation of the pseudo-response, residual covariance, and polygenic variance components. Under the null model, we obtain the pseudo-response, residual covariance matrix, polygenic variance component, and marginal covariance matrix under the null model 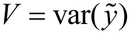. Using the annihilator matrix *P* = *V* ^−1^ −*V* ^−1^*A*(*A*^*T*^*V* ^−1^*A*)^−1^ *A*^*T*^*V* ^−1^ , the score test statistics is

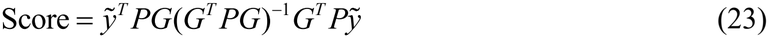

Under the null hypothesis, the score test follows a Chi-square distribution with *q* = 1 degree of freedom for ordinal traits and *q* = *C* −1 for nominal traits. The score test is equivalent to the Wald test in Equation (22) computed from the null-model pseudo-response and null-model covariance structure. Full derivations of the score vector and information matrix are detailed in **Supplementary Note 4**.

#### 2.5.4 Population parameters previously defined (P3D)

The population parameters previously determined (P3D) method fixes the polygenic variance component at the value estimated from the null model. Unlike the score test, however, P3D still updates the marker-specific pseudo-response during genome scanning. For each marker, a marker-specific working model is fitted with the fixed polygenic variance component. The IBLUP loop is still performed, so the pseudo-response, residual covariance matrix, fixed effects, marker effect, polygenic effects, and linear predictor are updated for that marker. Therefore, the pseudo-response subscripted *m*, 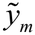, indicates that the pseudo-response is allowed to vary across *m* markers, even though the polygenic variance component remains fixed at its null-model estimate.

### 2.6 Software packages

All methods are implemented in an R package named CatGWAS (https://github.com/Jason-Teng/CatGWAS). The workflow includes null-model fitting, variance-component estimation, and genome-wide marker scanning with exact and approximate tests, including GLM, P3D, PSR, PSR-SD, and the SCORE test. For ordinal traits, CatGWAS supports both cumulative probit and cumulative logit links. The score test also includes a parallel-computing option for fast genome scanning in large genomic datasets. The exact mixed-model fitting routines for ordinal and nominal traits were checked against SAS PROC GLIMMIX. Example scripts, installation instructions, and documentation are available in the GitHub repository.

## 3 Results

### 3.1 Accuracy and computational efficiency of the methods

To evaluate the accuracy and computational efficiency of the proposed approximation strategies, we first compared each method with the full marker-wise categorical mixed-model fitting method using phenotypes constructed from a hybrid rice population consisting of 278 recombinant inbred lines (RILs) (Hua et al., 2002). The ordinal trait was generated by discretizing 1,000 grain weight (KGW) into three equally frequent ordered categories. All ordinal data analyses reported below used the cumulative probit link. The nominal trait was constructed from four standardized yield-related traits: KGW, grain yield (YIELD), number of grains per panicle (GRAIN), and number of tillers per plant (TILLER). For each individual, the category was assigned to the trait with the largest standardized trait value, producing a four-category unordered phenotype. We then compared the marker-level p-values produced by the different methods.

For both ordinal and nominal traits, the mixed model-based approximation methods showed close agreement with the exact categorical mixed model (**Figure 1**). These results indicate that the approximation methods largely preserved the marker-ranking behavior of the exact categorical mixed model. In contrast, the fixed effect GLM produced systematically smaller p-values for many markers, resulting in upward deviation from the diagonal. The deviation was more pronounced for the ordinal trait but was also present for the nominal trait, suggesting that failure to account for the polygenic random effect can inflate association signals in categorical trait GWAS. The Manhattan plots further supported this conclusion (**Supplementary Fig. 3**).

**Figure 3.**
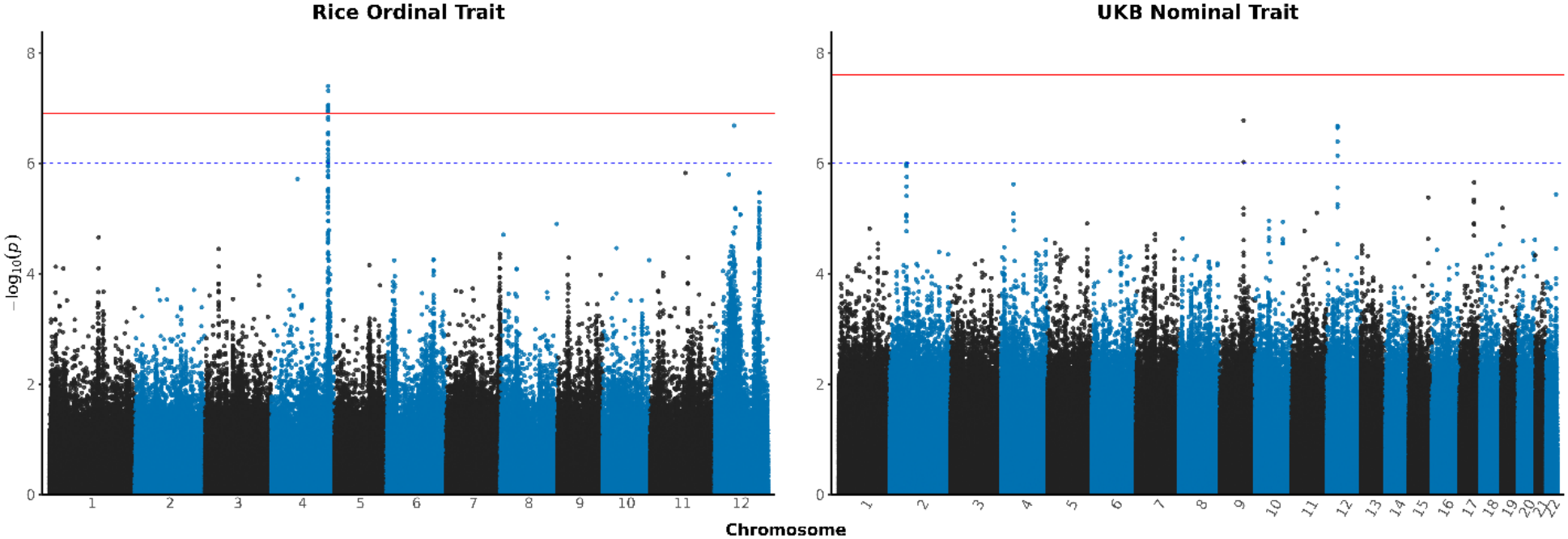
Manhattan plots for the rice leaf-blast severity ordinal trait analyzed using PSR-SD (left panel) and the UK Biobank occupational class nominal trait analyzed using the SCORE method. Alternating colors indicate chromosomes. The red solid line marks the Bonferroni genome-wide threshold, and the blue dashed line marks the suggestive threshold (−log_10_ (*P*) = 6).

To compare the computational efficiency, we summarized the runtime of each scanning method in **Table 2**. For ordinal traits, the exact method required 13.60 hours, whereas P3D and PSR reduced the runtime to 30.61 and 23.29 minutes, respectively. PSR-SD further reduced the runtime to 26.12 seconds, and the score test (SCORE) was the fastest method, requiring only 0.56 seconds. For nominal traits, the exact method required 13.64 hours, whereas P3D, PSR and SCORE reduced the runtime to 26.77 minutes, 1.62 hours, and 3.14 seconds, respectively. These results demonstrate that the approximation methods substantially reduced the computational cost of categorical mixed model GWAS while retaining genome-wide association patterns similar to those of the exact method.

**Table 2.** Comparison of computational times for all methods.

| Trait type | EXACT | GLM | P3D | PSR | PSR-SD | SCORE |
|---|---|---|---|---|---|---|
| Ordinal | 13.60 hours | 17.21 mins | 30.61 mins | 23.29 mins | 26.12 secs | 0.56 secs |
| Nominal | 13.64 hours | 28.34 mins | 26.77 mins | 1.62 hours | NA | 3.14 secs |

### 3.2 Power comparison using ROC curves

To evaluate the detection performance of the proposed categorical GWAS methods, we conducted simulation studies using the kinship matrix calculated from the 1619 bins of the hybrid rice population. Polygenic effects and residual errors were generated with variance components 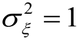 and *σ* ^2^ = 1 , respectively. We used Bin728 as the simulated QTL and added an additive genetic effect at this locus. The effect size of the QTL ranged from 0 to 0.75 incremented by 0.15. We also included Bin1619 as a null marker to monitor the type 1 error, with no QTL effect assigned to this locus. Bin1619 was not in linkage disequilibrium with the simulated QTL marker, as the correlation between Bin728 and Bin1619 was -0.02. For each simulated dataset, we analyzed both the simulated QTL and the null marker using the exact method, GLM, P3D, PSR, and SCORE. For ordinal traits, we also included PSR-SD. We used ROC curves to assess the ability of each method to distinguish QTL markers from null markers in **Figure 2**. For each QTL effect size, the power was calculated from the p-values of the simulated QTL, whereas the type 1 error was calculated from the p-values of the null marker across a range of significance thresholds. The area under the ROC curve was used as a summary measure of discrimination performance.

For both ordinal and nominal traits, all methods showed limited discrimination when the QTL effect was absent or weak, with AUC values close to 0.5 under the null model setting. As the QTL effect increased, the ROC curves shifted toward the upper-left corner and the AUC values increased, indicating improved separation between the QTL and the null marker. The mixed model-based methods showed highly similar ROC patterns to the exact categorical mixed model across most effect sizes. Although GLM produced competitive AUC values in some settings, this result should be interpreted together with the p-value comparison and Manhattan plots. Because GLM tended to produce smaller p-values and stronger genome-wide signals than the exact mixed model, its apparent detection performance may partly reflect inflated association signals caused by ignoring the polygenic random effect. Overall, the ROC analysis shows that the approximate mixed model methods retained much of the QTL detection performance of the exact categorical mixed model for both ordinal and nominal traits. These results further support the use of approximation categorical mixed model GWAS as a computationally efficient alternative to the exact method.

### 3.3 Real data analysis

We applied the proposed categorical GWAS methods to two real data examples representing both ordinal and nominal phenotypes. For the ordinal data analysis, we used the rice diversity panel 1 (RDP1) leaf-blast severity phenotype. Leaf-blast severity was scored from 0 (no disease) to 9 (plant death) following inoculation with a mixture of three U.S. blast races (Zhao et al., 2011).

To create biologically interpretable ordered categories while maintaining sufficient sample size within each group, the scores were classified as resistant (≤3), intermediate (>3 and <6), or susceptible (≥6). Genotypes were obtained from the high density rice array (HDRA), which contains approximately 700,000 SNPs across diverse rice accessions (McCouch et al., 2016). Phenotypes and HDRA genotypes were matched using the NSFTV accession identifiers. For the nominal analysis, we used the UK Biobank occupational class phenotype derived from the UK Standard Occupational Classification 2000 (SOC2000) major groups. Managers, professional occupations, and associate professional occupations were grouped as high occupational class; administrative, skilled trades, and personal service occupations were grouped as intermediate occupational class; and sales, process and machine operatives, and elementary occupations were grouped as routine/manual occupational class. This grouping provides a multinomial phenotype suitable for evaluating the proposed nominal GWAS framework.

In the rice leaf-blast ordinal analysis, the PSR-SD method identified a strong association peak on chromosome 4 around 31.3–31.4 Mb (**Figure 3**). This region overlaps a previously reported cluster of rice blast resistance genes on chromosome 4 (Fukuoka et al., 2012). The lead marker, SNP-4.31396320, was located at 31,396,320 bp, approximately 57 kb downstream of the *Pi63*-associated locus (LOC_Os04g52970). *Pi63* is a cloned CC-NBS-LRR gene that confers isolate-specific resistance to rice blast, supporting the biological relevance of the detected association (Xu et al., 2014). In the UK Biobank occupational class analysis, the score test identified eight SNPs with suggestive evidence of association *P* < 1×10^−6^ on chromosomes 2, 9, and 12, although none reached the conservative Bonferroni genome-wide significance threshold. Notably, rs4743729 on chromosome 9 has previously been reported in a GWAS of educational attainment (Okbay et al., 2022). The A allele, which was associated with lower educational attainment in the previous GWAS, was also associated with increased odds of manual relative to professional occupations in our analysis, indicating a consistent direction of effect across the two related phenotypes. Together, these examples demonstrate that the proposed framework can be applied to both ordinal and nominal phenotypes in real genomic datasets.

## 4 Discussion

We developed a GLMM-based GWAS framework for ordinal and nominal traits that accounts for sample relatedness through a GRM. The proposed framework directly models the categorical response structure, avoiding arbitrary numerical scores or the collapse of multicategory traits into binary outcomes. Although the exact method is computationally expensive, the approximate methods closely reproduced its marker-level results while substantially reducing computational time. We recommend PSR-SD for balancing accuracy and speed in ordinal GWAS and the score test for computationally efficient scans of both ordinal and nominal traits.

Another important finding is that ignoring the polygenic effect can lead to unreliable association results. The fixed effect GLM is simple to implement, but it does not account for relatedness or population structure. In structured or related samples, this can inflate false positives and distort the ranking of markers. In addition, GLM was not the fastest method in our comparison, indicating that its simplicity does not necessarily provide the greatest computational advantage. By incorporating a kinship-based random effect, the proposed GLMM methods provide a more appropriate framework for testing marker effects in categorical traits, particularly in plant, animal, and human populations where genetic relatedness is common.

Several practical considerations remain. First, the balance among phenotypic categories should be examined before analysis. Sparse categories and rare outcome classes can affect convergence of the exact method, and the stability of marker effect estimates. In applications with severe class imbalance, resampling strategies such as SMOTE, which generates synthetic samples for minority classes, may be considered as a preprocessing or sensitivity-analysis strategy (Chawla et al., 2002). However, their use in GWAS should be evaluated carefully because synthetic samples may alter the genotype-phenotype structure and relatedness pattern. Second, several approximate methods rely on variance components estimated from pseudo responses under the null model, which may be biased. However, previous studies suggested that such bias does not necessarily inflate type 1 error rates in association tests (Bi et al., 2021). More accurate estimation may nevertheless be important when variance components or heritability are of primary interest. Therefore, our software allows users to provide external variance components and offers a Laplace approximation for nominal traits (Handayani et al., 2017).

## Data availability

RDP1 phenotype data are publicly available from the USDA-ARS Genetic Stocks Oryza Collection (https://www.ars.usda.gov/southeast-area/stuttgart-ar/dale-bumpers-national-rice-research-center/docs/gsor-collection-rice-diversity-panel-1/). The approximately 700,000-SNP High Density Rice Array genotype dataset is available from NCBI GEO under accession GSE71553. The UK Biobank (UKB) data can be accessed through the UKB Research Analysis Platform (RAP) following approval via the UKB access system (https://www.ukbiobank.ac.uk).

## Acknowledgements

The project was partially supported by the National Natural Science Foundation of China [32494801].

## Ethics declaration

This study used existing datasets and involved no new human or animal data collection. UK Biobank data were accessed under an approved application and covered by existing ethics approval and participant consent.

## Author contributions

S.X. conceived the study. G.C. conducted preliminary exploration. S.X. and C.T. developed the methods. C.T. developed the software, performed the analyses, interpreted the results, generated the figures, and wrote the manuscript. Q.W. provided access to the UK Biobank data. C.L. assisted with UK Biobank data preprocessing, and Z.Z. contributed to subsequent data curation and quality control. S.X. edited the manuscript. L.Y. and S.Z. provided suggestions. S.X., X.L., and Q.W. supervised the research. All authors reviewed the manuscript.

