## Supplementary Information for "Genome-wide Association Studies for Categorical Traits"

### Supplementary Note 1: Proof of a generalized inverse of the variance matrix

The variance matrix is $V_j = \text{diag}(\mu_j) - \mu_j \mu_j^T$ and let $V_j^- = \text{diag}(1/\mu_j)$, here is the proof that $V_j^-$ is a generalized inverse of $V_j$.

$$
\begin{aligned}
V_j V_j^- V_j &= \left[ \texttt{diag}(\mu_j) - \mu_j \mu_j^T \right] \texttt{diag}(1/\mu_j) \left[ \texttt{diag}(\mu_j) - \mu_j \mu_j^T \right] \\
&= \left[ I - \mu_j \mu_j^T \texttt{diag}(1/\mu_j) \right] \left[ \texttt{diag}(\mu_j) - \mu_j \mu_j^T \right] \\
&= \texttt{diag}(\mu_j) - \mu_j \mu_j^T \texttt{diag}(1/\mu_j) \texttt{diag}(\mu_j) - \mu_j \mu_j^T + \mu_j \mu_j^T \texttt{diag}(1/\mu_j) \mu_j \mu_j^T \\
&= \texttt{diag}(\mu_j) - 2\mu_j \mu_j^T + \mu_j [\mu_j^T \texttt{diag}(1/\mu_j) \mu_j] \mu_j^T \\
&= \texttt{diag}(\mu_j) - 2\mu_j \mu_j^T + \mu_j \mu_j^T \\
&= \texttt{diag}(\mu_j) - \mu_j \mu_j^T \\
&= V_j
\end{aligned}
$$

This proof requires $\mu_j^T \texttt{diag}(1/\mu_j) \mu_j = \sum_{k=1}^{C} \mu_{jk} = 1$.

### Supplementary Note 2: Illustration of the multinomial linear mixed model

#### 1 Ordinal traits

We now use an example with $n = 3$ and $C = 3$ to illustrate the notation of the ordinal model. The linear mixed model for the pseudo response variable is

$$\tilde{y}_{6\times 1} = A_{6\times 2}\alpha_{2\times 1} + G_{6\times 1}\gamma_{1\times 1} + Q_{6\times 3}\xi_{3\times 1} + \varepsilon_{6\times 1} \tag{1}$$

where

$$A_{6\times 2} = \begin{bmatrix} 1 \\ 1 \\ 1 \end{bmatrix} \otimes \begin{bmatrix} 1 & 0 \\ 0 & 1 \end{bmatrix} = \begin{bmatrix} 1 & 0 \\ 0 & 1 \\ 1 & 0 \\ 0 & 1 \\ 1 & 0 \\ 0 & 1 \end{bmatrix}, \; G_{6\times 1} = \begin{bmatrix} Z_1 \\ Z_2 \\ Z_3 \end{bmatrix} \otimes \begin{bmatrix} 1 \\ 1 \end{bmatrix} = \begin{bmatrix} Z_1 \\ Z_1 \\ Z_2 \\ Z_2 \\ Z_3 \\ Z_3 \end{bmatrix}, \; Q_{6\times 3} = \begin{bmatrix} 1 & 0 & 0 \\ 0 & 1 & 0 \\ 0 & 0 & 1 \end{bmatrix} \otimes \begin{bmatrix} 1 \\ 1 \end{bmatrix} = \begin{bmatrix} 1 & 0 & 0 \\ 1 & 0 & 0 \\ 0 & 1 & 0 \\ 0 & 1 & 0 \\ 0 & 0 & 1 \\ 0 & 0 & 1 \end{bmatrix}$$

Therefore, the elements in detail of Equation (1) are

$$\begin{bmatrix} \tilde{y}_1 \\ \tilde{y}_2 \\ \tilde{y}_3 \\ \tilde{y}_4 \\ \tilde{y}_5 \\ \tilde{y}_6 \end{bmatrix} = \begin{bmatrix} 1 & 0 \\ 0 & 1 \\ 1 & 0 \\ 0 & 1 \\ 1 & 0 \\ 0 & 1 \end{bmatrix} \begin{bmatrix} \alpha_1 \\ \alpha_2 \end{bmatrix} + \begin{bmatrix} Z_1 \\ Z_1 \\ Z_2 \\ Z_2 \\ Z_3 \\ Z_3 \end{bmatrix} [\gamma] + \begin{bmatrix} 1 & 0 & 0 \\ 1 & 0 & 0 \\ 0 & 1 & 0 \\ 0 & 1 & 0 \\ 0 & 0 & 1 \\ 0 & 0 & 1 \end{bmatrix} \begin{bmatrix} \xi_1 \\ \xi_2 \\ \xi_3 \end{bmatrix} + \begin{bmatrix} \varepsilon_1 \\ \varepsilon_2 \\ \varepsilon_3 \\ \varepsilon_4 \\ \varepsilon_5 \\ \varepsilon_6 \end{bmatrix} \tag{2}$$

The variance of $\tilde{y}$ is

$$\text{var}(\tilde{y}) = V = QKQ^T\sigma_\xi^2 + R \tag{3}$$

where $K$ is an $n \times n$ kinship matrix. We can show that

$$QKQ^T = (I_n \otimes J_{C-1})K(I_n \otimes J_{C-1})^T = K \otimes (J_{C-1}J_{C-1}^T)$$

where

$$J_{C-1} = \begin{bmatrix} 1 \\ 1 \end{bmatrix} \text{ and } J_{C-1}J_{C-1}^T = \begin{bmatrix} 1 & 1 \\ 1 & 1 \end{bmatrix}$$

Therefore,

$$QKQ^T = K \otimes (J_{C-1}J_{C-1}^T) = \begin{bmatrix} K_{11} & K_{11} & K_{12} & K_{12} & K_{13} & K_{13} \\ K_{11} & K_{11} & K_{12} & K_{12} & K_{13} & K_{13} \\ K_{21} & K_{21} & K_{22} & K_{22} & K_{23} & K_{23} \\ K_{21} & K_{21} & K_{22} & K_{22} & K_{23} & K_{23} \\ K_{31} & K_{31} & K_{32} & K_{32} & K_{33} & K_{33} \\ K_{31} & K_{31} & K_{32} & K_{32} & K_{33} & K_{33} \end{bmatrix}$$

We also know that the $R$ matrix is

$$R = \begin{bmatrix} R_{11} & R_{12} & 0 & 0 & 0 & 0 \\ R_{21} & R_{22} & 0 & 0 & 0 & 0 \\ 0 & 0 & R_{33} & R_{34} & 0 & 0 \\ 0 & 0 & R_{43} & R_{44} & 0 & 0 \\ 0 & 0 & 0 & 0 & R_{55} & R_{56} \\ 0 & 0 & 0 & 0 & R_{65} & R_{66} \end{bmatrix}$$

Finally, the detailed expression of the variance matrix is

$$V = \text{var}\begin{bmatrix} \tilde{y}_1 \\ \tilde{y}_2 \\ \tilde{y}_3 \\ \tilde{y}_4 \\ \tilde{y}_5 \\ \tilde{y}_6 \end{bmatrix} = \begin{bmatrix} K_{11} & K_{11} & K_{12} & K_{12} & K_{13} & K_{13} \\ K_{11} & K_{11} & K_{12} & K_{12} & K_{13} & K_{13} \\ K_{21} & K_{21} & K_{22} & K_{22} & K_{23} & K_{23} \\ K_{21} & K_{21} & K_{22} & K_{22} & K_{23} & K_{23} \\ K_{31} & K_{31} & K_{32} & K_{32} & K_{33} & K_{33} \\ K_{31} & K_{31} & K_{32} & K_{32} & K_{33} & K_{33} \end{bmatrix} \sigma_{\xi}^2 + \begin{bmatrix} R_{11} & R_{12} & 0 & 0 & 0 & 0 \\ R_{21} & R_{22} & 0 & 0 & 0 & 0 \\ 0 & 0 & R_{33} & R_{34} & 0 & 0 \\ 0 & 0 & R_{43} & R_{44} & 0 & 0 \\ 0 & 0 & 0 & 0 & R_{55} & R_{56} \\ 0 & 0 & 0 & 0 & R_{65} & R_{66} \end{bmatrix}$$

We now use a numerical example to demonstrate how to generate the pseudo response variable. Assume that the genotype indicators for the three individuals are

$$Z = \begin{bmatrix} Z_1 \\ Z_2 \\ Z_3 \end{bmatrix} = \begin{bmatrix} 1 \\ 0 \\ 2 \end{bmatrix}$$

Let us assume that the ordinal phenotypes of the three individuals are

$$S = \begin{bmatrix} 3 \\ 1 \\ 2 \end{bmatrix}$$

which is converted into multivariate responses for the three individuals,

$$\begin{bmatrix} y_{11} \\ y_{12} \\ y_{13} \end{bmatrix} = \begin{bmatrix} 0 \\ 0 \\ 1 \end{bmatrix}, \quad \begin{bmatrix} y_{21} \\ y_{22} \\ y_{23} \end{bmatrix} = \begin{bmatrix} 1 \\ 0 \\ 0 \end{bmatrix}, \quad \text{and } \begin{bmatrix} y_{31} \\ y_{32} \\ y_{33} \end{bmatrix} = \begin{bmatrix} 0 \\ 1 \\ 0 \end{bmatrix}$$

respectively. Let the kinship matrix be

$$K = \begin{bmatrix} 1 & 0.5 & 0 \\ 0.5 & 1 & 0.25 \\ 0 & 0.25 & 1 \end{bmatrix}$$

Assume that the polygenic variance is $\sigma_{\xi}^2 = 0.75$. The intercepts, the marker effect and the polygenic effects are set at

$$\begin{bmatrix} \alpha_1 \\ \alpha_2 \end{bmatrix} = \begin{bmatrix} 0.497376 \\ 1.788942 \end{bmatrix}, \; \gamma = -1.05856, \text{ and } \xi = \begin{bmatrix} -0.52484 \\ 0.087474 \\ 0.43737 \end{bmatrix}$$

The $2n = 6$ linear predictors are

$$\eta = \begin{bmatrix} 1 & 0 \\ 0 & 1 \\ 1 & 0 \\ 0 & 1 \\ 1 & 0 \\ 0 & 1 \end{bmatrix} \begin{bmatrix} 0.497376 \\ 1.788942 \end{bmatrix} + \begin{bmatrix} 1 \\ 1 \\ 0 \\ 0 \\ 2 \\ 2 \end{bmatrix} \begin{bmatrix} -1.05856 \end{bmatrix} + \begin{bmatrix} 1 & 0 & 0 \\ 1 & 0 & 0 \\ 0 & 1 & 0 \\ 0 & 1 & 0 \\ 0 & 0 & 1 \\ 0 & 0 & 1 \end{bmatrix} \begin{bmatrix} -0.52484 \\ 0.087474 \\ 0.43737 \end{bmatrix} = \begin{bmatrix} -1.08603 \\ 0.205541 \\ 0.58485 \\ 1.876416 \\ -1.18237 \\ 0.109197 \end{bmatrix}$$

The derivative matrices for the three individuals are

$$\Delta_1 = \begin{bmatrix} 0.221205 & 0 \\ -0.22121 & 0.390604 \\ 0 & -0.3906 \end{bmatrix}, \; \Delta_2 = \begin{bmatrix} 0.336229 & 0 \\ -0.33623 & 0.068604 \\ 0 & -0.0686 \end{bmatrix}, \text{ and } \Delta_3 = \begin{bmatrix} 0.198307 & 0 \\ -0.19831 & 0.396571 \\ 0 & -0.396571 \end{bmatrix}$$

The generalized inverses corresponding to the three derivative matrices are

$$\Delta_1^- = (\Delta_1^T V_1^- \Delta_1)^{-1} \Delta_1^T V_1^- = \begin{bmatrix} 3.893414 & -0.62716 & -0.62715 \\ 1.071567 & 1.071597 & -1.4885 \end{bmatrix}$$

$$\Delta_2^- = (\Delta_2^T V_2^- \Delta_2)^{-1} \Delta_2^T V_2^- = \begin{bmatrix} 0.830738 & -2.14337 & -2.14324 \\ 0.441618 & 0.441646 & -14.1339 \end{bmatrix}$$

$$\Delta_3^- = (\Delta_3^T V_3^- \Delta_3)^{-1} \Delta_3^T V_3^- = \begin{bmatrix} 4.444845 & -0.5977 & -0.59768 \\ 1.151128 & 1.151163 & -1.37042 \end{bmatrix}$$

The expectations of the three individuals for the three categories are

$$\begin{bmatrix} \mu_{11} \\ \mu_{12} \\ \mu_{13} \end{bmatrix} = \begin{bmatrix} 0.138734 \\ 0.442691 \\ 0.418575 \end{bmatrix}, \; \begin{bmatrix} \mu_{21} \\ \mu_{22} \\ \mu_{23} \end{bmatrix} = \begin{bmatrix} 0.720676 \\ 0.249025 \\ 0.030299 \end{bmatrix}, \text{ and } \begin{bmatrix} \mu_{31} \\ \mu_{32} \\ \mu_{33} \end{bmatrix} = \begin{bmatrix} 0.11853 \\ 0.424947 \\ 0.456523 \end{bmatrix}$$

Therefore, the residuals in the ordinal scale are

$$\begin{bmatrix} y_{11} - \mu_{11} \\ y_{12} - \mu_{12} \\ y_{13} - \mu_{13} \end{bmatrix} = \begin{bmatrix} 0 \\ 0 \\ 1 \end{bmatrix} - \begin{bmatrix} 0.138734 \\ 0.442691 \\ 0.418575 \end{bmatrix} = \begin{bmatrix} -0.13873 \\ -0.44269 \\ 0.581425 \end{bmatrix}$$

$$\begin{bmatrix} y_{21} - \mu_{21} \\ y_{22} - \mu_{22} \\ y_{23} - \mu_{23} \end{bmatrix} = \begin{bmatrix} 1 \\ 0 \\ 0 \end{bmatrix} - \begin{bmatrix} 0.720676 \\ 0.249025 \\ 0.030299 \end{bmatrix} = \begin{bmatrix} 0.279324 \\ -0.24903 \\ -0.0303 \end{bmatrix}$$

$$\begin{bmatrix} y_{31} - \mu_{31} \\ y_{32} - \mu_{32} \\ y_{33} - \mu_{33} \end{bmatrix} = \begin{bmatrix} 0 \\ 1 \\ 0 \end{bmatrix} - \begin{bmatrix} 0.11853 \\ 0.424947 \\ 0.456523 \end{bmatrix} = \begin{bmatrix} -0.11853 \\ 0.575053 \\ -0.45652 \end{bmatrix}$$

The residuals in the linear scale corresponding to the three residuals in the ordinal scale are

$$\Delta_1^-(y_1-\mu_1)=\begin{bmatrix}3.893414 & -0.62716 & -0.62715\\ 1.071567 & 1.071597 & -1.4885\end{bmatrix}\begin{bmatrix}-0.13873\\ -0.44269\\ 0.581425\end{bmatrix}=\begin{bmatrix}-0.62715\\ -1.4885\end{bmatrix}$$

$$\Delta_2^-(y_2-\mu_2)=\begin{bmatrix}0.830738 & -2.14337 & -2.14324\\ 0.441618 & 0.441646 & -14.1339\end{bmatrix}\begin{bmatrix}0.279324\\ -0.24903\\ -0.0303\end{bmatrix}=\begin{bmatrix}0.830738\\ 0.441618\end{bmatrix}$$

$$\Delta_3^-(y_3-\mu_3)=\begin{bmatrix}4.444845 & -0.5977 & -0.59768\\ 1.151128 & 1.151163 & -1.37042\end{bmatrix}\begin{bmatrix}-0.11853\\ 0.575053\\ -0.45652\end{bmatrix}=\begin{bmatrix}-0.5977\\ 1.151163\end{bmatrix}$$

The pseudo response variables are

$$\tilde{y}=\Delta^-(y-\mu)+\eta=\begin{bmatrix}-0.62715\\ -1.4885\\ 0.830738\\ 0.441618\\ -0.5977\\ 1.151163\end{bmatrix}+\begin{bmatrix}-1.08603\\ 0.205541\\ 0.58485\\ 1.876416\\ -1.18237\\ 0.109197\end{bmatrix}=\begin{bmatrix}-1.71317\\ -1.28296\\ 1.415587\\ 2.318033\\ -1.78007\\ 1.26036\end{bmatrix}$$

The residual covariance structure is

$$R=\begin{bmatrix}2.441842 & 0.672058 & 0 & 0 & 0 & 0\\ 0.672058 & 1.595094 & 0 & 0 & 0 & 0\\ 0 & 0 & 1.78061 & 0.946567 & 0 & 0\\ 0 & 0 & 0.946567 & 6.242273 & 0 & 0\\ 0 & 0 & 0 & 0 & 2.656713 & 0.688037\\ 0 & 0 & 0 & 0 & 0.688037 & 1.57759\end{bmatrix}$$

The polygenic covariance matrix is

$$QKQ^T\sigma_\xi^2=\begin{bmatrix}0.75 & 0.75 & 0.375 & 0.375 & 0 & 0\\ 0.75 & 0.75 & 0.375 & 0.375 & 0 & 0\\ 0.375 & 0.375 & 0.75 & 0.75 & 0.1875 & 0.1875\\ 0.375 & 0.375 & 0.75 & 0.75 & 0.1875 & 0.1875\\ 0 & 0 & 0.1875 & 0.1875 & 0.75 & 0.75\\ 0 & 0 & 0.1875 & 0.1875 & 0.75 & 0.75\end{bmatrix}$$

The variance of the pseudo response is

$$\text{var}(\tilde{y}) = V = QKQ^T\sigma_{\xi}^2 + R = \begin{bmatrix} 3.191842 & 1.422058 & 0.375 & 0.375 & 0 & 0 \\ 1.422058 & 2.345094 & 0.375 & 0.375 & 0 & 0 \\ 0.375 & 0.375 & 2.53061 & 1.696567 & 0.1875 & 0.1875 \\ 0.375 & 0.375 & 1.696567 & 6.992273 & 0.1875 & 0.1875 \\ 0 & 0 & 0.1875 & 0.1875 & 3.406713 & 1.438037 \\ 0 & 0 & 0.1875 & 0.1875 & 1.438037 & 2.32759 \end{bmatrix}$$

#### 2 Nominal traits

Again, we use the same example with $n = 3$ and $C = 3$ to illustrate the notation of the nominal model. The linear mixed model for the pseudo response variable is

$$\tilde{y}_{6\times1} = A_{6\times2}\alpha_{2\times1} + G_{6\times2}\gamma_{2\times1} + \xi_{6\times1} + \varepsilon_{6\times1} \tag{4}$$

where

$$A_{6\times2} = \begin{bmatrix} 1 \\ 1 \\ 1 \end{bmatrix} \otimes \begin{bmatrix} 1 & 0 \\ 0 & 1 \end{bmatrix} = \begin{bmatrix} 1 & 0 \\ 0 & 1 \\ 1 & 0 \\ 0 & 1 \\ 1 & 0 \\ 0 & 1 \end{bmatrix}, \; G_{6\times2} = \begin{bmatrix} Z_1 \\ Z_2 \\ Z_3 \end{bmatrix} \otimes \begin{bmatrix} 1 & 0 \\ 0 & 1 \end{bmatrix} = \begin{bmatrix} Z_1 & 0 \\ 0 & Z_1 \\ Z_2 & 0 \\ 0 & Z_2 \\ Z_3 & 0 \\ 0 & Z_3 \end{bmatrix}$$

Therefore, the elements of Equation (4) in detail are

$$\begin{bmatrix} \tilde{y}_1 \\ \tilde{y}_2 \\ \tilde{y}_3 \\ \tilde{y}_4 \\ \tilde{y}_5 \\ \tilde{y}_6 \end{bmatrix} = \begin{bmatrix} 1 & 0 \\ 0 & 1 \\ 1 & 0 \\ 0 & 1 \\ 1 & 0 \\ 0 & 1 \end{bmatrix} \begin{bmatrix} \alpha_1 \\ \alpha_2 \end{bmatrix} + \begin{bmatrix} Z_1 & 0 \\ 0 & Z_1 \\ Z_2 & 0 \\ 0 & Z_2 \\ Z_3 & 0 \\ 0 & Z_3 \end{bmatrix} \begin{bmatrix} \gamma_1 \\ \gamma_2 \end{bmatrix} + \begin{bmatrix} \xi_1 \\ \xi_2 \\ \xi_3 \\ \xi_4 \\ \xi_5 \\ \xi_6 \end{bmatrix} + \begin{bmatrix} \varepsilon_1 \\ \varepsilon_2 \\ \varepsilon_3 \\ \varepsilon_4 \\ \varepsilon_5 \\ \varepsilon_6 \end{bmatrix} \tag{5}$$

The variance of $\tilde{y}$ is

$$\text{var}(\tilde{y}) = V = \text{var}(\xi) + \text{var}(\varepsilon) = K \otimes \Sigma_{\xi} + R \tag{6}$$

where $K$ is an $n \times n$ kinship matrix and

$$\Sigma_{\xi} = \begin{bmatrix} \sigma_1^2 & 0 \\ 0 & \sigma_2^2 \end{bmatrix} \tag{7}$$

The polygenic covariance matrix is

$$K \otimes \Sigma_{\xi} = \begin{bmatrix} K_{11} & K_{12} & K_{13} \\ K_{21} & K_{22} & K_{23} \\ K_{31} & K_{32} & K_{33} \end{bmatrix} \otimes \begin{bmatrix} \sigma_1^2 & 0 \\ 0 & \sigma_2^2 \end{bmatrix} = \begin{bmatrix} K_{11}\sigma_1^2 & 0 & K_{12}\sigma_1^2 & 0 & K_{13}\sigma_1^2 & 0 \\ 0 & K_{11}\sigma_2^2 & 0 & K_{12}\sigma_2^2 & 0 & K_{13}\sigma_2^2 \\ K_{21}\sigma_1^2 & 0 & K_{22}\sigma_1^2 & 0 & K_{23}\sigma_1^2 & 0 \\ 0 & K_{21}\sigma_2^2 & 0 & K_{22}\sigma_2^2 & 0 & K_{23}\sigma_2^2 \\ K_{31}\sigma_1^2 & 0 & K_{32}\sigma_1^2 & 0 & K_{33}\sigma_1^2 & 0 \\ 0 & K_{31}\sigma_2^2 & 0 & K_{32}\sigma_2^2 & 0 & K_{33}\sigma_2^2 \end{bmatrix}$$

We also know that the $R$ matrix is

$$R = \begin{bmatrix} R_{11} & R_{12} & 0 & 0 & 0 & 0 \\ R_{21} & R_{22} & 0 & 0 & 0 & 0 \\ 0 & 0 & R_{33} & R_{34} & 0 & 0 \\ 0 & 0 & R_{43} & R_{44} & 0 & 0 \\ 0 & 0 & 0 & 0 & R_{55} & R_{56} \\ 0 & 0 & 0 & 0 & R_{65} & R_{66} \end{bmatrix}$$

Finally, the variance matrix of the pseudo response variable is

$$V = \text{var} \begin{bmatrix} \tilde{y}_1 \\ \tilde{y}_2 \\ \tilde{y}_3 \\ \tilde{y}_4 \\ \tilde{y}_5 \\ \tilde{y}_6 \end{bmatrix} = \begin{bmatrix} K_{11}\sigma_1^2 & 0 & K_{12}\sigma_1^2 & 0 & K_{13}\sigma_1^2 & 0 \\ 0 & K_{11}\sigma_2^2 & 0 & K_{12}\sigma_2^2 & 0 & K_{13}\sigma_2^2 \\ K_{21}\sigma_1^2 & 0 & K_{22}\sigma_1^2 & 0 & K_{23}\sigma_1^2 & 0 \\ 0 & K_{21}\sigma_2^2 & 0 & K_{22}\sigma_2^2 & 0 & K_{23}\sigma_2^2 \\ K_{31}\sigma_1^2 & 0 & K_{32}\sigma_1^2 & 0 & K_{33}\sigma_1^2 & 0 \\ 0 & K_{31}\sigma_2^2 & 0 & K_{32}\sigma_2^2 & 0 & K_{33}\sigma_2^2 \end{bmatrix} + \begin{bmatrix} R_{11} & R_{12} & 0 & 0 & 0 & 0 \\ R_{21} & R_{22} & 0 & 0 & 0 & 0 \\ 0 & 0 & R_{33} & R_{34} & 0 & 0 \\ 0 & 0 & R_{43} & R_{44} & 0 & 0 \\ 0 & 0 & 0 & 0 & R_{55} & R_{56} \\ 0 & 0 & 0 & 0 & R_{65} & R_{66} \end{bmatrix}$$

We now provide a numerical example to demonstrate how to generate the pseudo response variable. Assume that the genotype indicators for the three individuals are

$$Z = \begin{bmatrix} Z_1 \\ Z_2 \\ Z_3 \end{bmatrix} = \begin{bmatrix} 1 \\ 0 \\ 2 \end{bmatrix}$$

Let us assume that the nominal phenotypes of the three individuals are

$$S = \begin{bmatrix} 3 \\ 1 \\ 2 \end{bmatrix}$$

which are converted into multivariate $y$ as

$$\begin{bmatrix} y_{11} \\ y_{12} \\ y_{13} \end{bmatrix} = \begin{bmatrix} 0 \\ 0 \\ 1 \end{bmatrix}, \quad \begin{bmatrix} y_{21} \\ y_{22} \\ y_{23} \end{bmatrix} = \begin{bmatrix} 1 \\ 0 \\ 0 \end{bmatrix}, \quad \text{and} \begin{bmatrix} y_{31} \\ y_{32} \\ y_{33} \end{bmatrix} = \begin{bmatrix} 0 \\ 1 \\ 0 \end{bmatrix}$$

Let us use the same kinship matrix

$$K = \begin{bmatrix} 1 & 0.5 & 0 \\ 0.5 & 1 & 0.25 \\ 0 & 0.25 & 1 \end{bmatrix}$$

Assume that the polygenic variance matrix is

$$\Sigma_{\xi} = \begin{bmatrix} \sigma_1^2 & 0 \\ 0 & \sigma_2^2 \end{bmatrix} = \begin{bmatrix} 0.75 & 0 \\ 0 & 0.75 \end{bmatrix}$$

Let the intercepts, the marker effect and the polygenic effects be

$$\begin{bmatrix} \alpha_1 \\ \alpha_2 \end{bmatrix} = \begin{bmatrix} 1.558778219 \\ -1.441131783 \end{bmatrix}, \ \gamma = \begin{bmatrix} -1.558778219 \\ 1.441131783 \end{bmatrix}, \text{ and } \xi = \begin{bmatrix} -0.176469654 \\ -0.176469654 \\ 0.029411609 \\ 0.029411609 \\ 0.147058045 \\ 0.147058045 \end{bmatrix}$$

The $2n = 6$ linear predictors are

$$\eta = \begin{bmatrix} 1 & 0 \\ 0 & 1 \\ 1 & 0 \\ 0 & 1 \\ 1 & 0 \\ 0 & 1 \end{bmatrix} \begin{bmatrix} 1.558778219 \\ -1.441131783 \end{bmatrix} + \begin{bmatrix} 1 & 0 \\ 0 & 1 \\ 0 & 0 \\ 0 & 0 \\ 2 & 0 \\ 0 & 2 \end{bmatrix} \begin{bmatrix} -1.558778219 \\ 1.441131783 \end{bmatrix} + \begin{bmatrix} -0.176469654 \\ -0.176469654 \\ 0.029411609 \\ 0.029411609 \\ 0.147058045 \\ 0.147058045 \end{bmatrix} = \begin{bmatrix} -0.1764697 \\ -0.1764697 \\ 1.5881898 \\ -1.4117202 \\ -1.4117202 \\ 1.5881898 \end{bmatrix}$$

The partial derivative matrices of the three individuals are

$$\Delta_1 = \begin{bmatrix} 0.2151 & -0.09809 \\ -0.09809 & 0.2151 \\ -0.11702 & -0.11702 \end{bmatrix}, \ \Delta_2 = \begin{bmatrix} 0.161557 & -0.03166 \\ -0.03166 & 0.038127 \\ -0.1299 & -0.00647 \end{bmatrix}, \text{ and } \Delta_3 = \begin{bmatrix} 0.038127 & -0.03166 \\ -0.03166 & 0.161557 \\ -0.00647 & -0.1299 \end{bmatrix}$$

The generalized inverses corresponding to the three derivative matrices are

$$\Delta_1^- = (\Delta_1^T V_1^- \Delta_1) \Delta_1^T V_1^- = \begin{bmatrix} 3.1928 & -0.0001 & -2.6762 \\ -0.0001 & 3.1928 & -2.6762 \end{bmatrix}$$

$$\Delta_2^- = (\Delta_2^T V_2^- \Delta_2) \Delta_2^T V_2^- = \begin{bmatrix} 1.2540 & -0.0015 & -6.1378 \\ -0.0001 & 25.1789 & -6.1363 \end{bmatrix}$$

$$\Delta_3^- = (\Delta_3^T V_3^- \Delta_3) \Delta_3^T V_3^- = \begin{bmatrix} 25.1789 & -0.0001 & -6.1363 \\ -0.0015 & 1.2540 & -6.1378 \end{bmatrix}$$

The expectations of the three individuals for the three categories are

$$\begin{bmatrix} \mu_{11} \\ \mu_{12} \\ \mu_{13} \end{bmatrix} = \begin{bmatrix} 0.31318527 \\ 0.313185 \\ 0.37363 \end{bmatrix}, \ \begin{bmatrix} \mu_{21} \\ \mu_{22} \\ \mu_{23} \end{bmatrix} = \begin{bmatrix} 0.79739308 \\ 0.039703 \\ 0.162904 \end{bmatrix}, \text{ and } \begin{bmatrix} \mu_{31} \\ \mu_{32} \\ \mu_{33} \end{bmatrix} = \begin{bmatrix} 0.03970344 \\ 0.797393 \\ 0.162904 \end{bmatrix}$$

Therefore, the residuals in the nominal scale are

$$\begin{bmatrix} y_{11}-\mu_{11} \\ y_{12}-\mu_{12} \\ y_{13}-\mu_{13} \end{bmatrix} = \begin{bmatrix} 0 \\ 0 \\ 1 \end{bmatrix} - \begin{bmatrix} 0.31318527 \\ 0.313185 \\ 0.37363 \end{bmatrix} = \begin{bmatrix} -0.31318527 \\ -0.31319 \\ 0.626371 \end{bmatrix}$$

$$\begin{bmatrix} y_{21}-\mu_{21} \\ y_{22}-\mu_{22} \\ y_{23}-\mu_{23} \end{bmatrix} = \begin{bmatrix} 1 \\ 0 \\ 0 \end{bmatrix} - \begin{bmatrix} 0.79739308 \\ 0.039703 \\ 0.162904 \end{bmatrix} = \begin{bmatrix} 0.20260692 \\ -0.0397 \\ -0.1629 \end{bmatrix}$$

$$\begin{bmatrix} y_{31}-\mu_{31} \\ y_{32}-\mu_{32} \\ y_{33}-\mu_{33} \end{bmatrix} = \begin{bmatrix} 0 \\ 1 \\ 0 \end{bmatrix} - \begin{bmatrix} 0.03970344 \\ 0.797393 \\ 0.162904 \end{bmatrix} = \begin{bmatrix} -0.03970344 \\ 0.202607 \\ -0.1629 \end{bmatrix}$$

The residuals in the linear scale corresponding to the three residuals in the nominal scale are

$$\Delta_1^-(y_1-\mu_1) = \begin{bmatrix} 3.1928 & -0.0001 & -2.6762 \\ -0.0001 & 3.1928 & -2.6762 \end{bmatrix} \begin{bmatrix} -0.31318527 \\ -0.31319 \\ 0.626371 \end{bmatrix} = \begin{bmatrix} -2.6762 \\ -2.6762 \end{bmatrix}$$

$$\Delta_2^-(y_2-\mu_2) = \begin{bmatrix} 1.2540 & -0.0015 & -6.1378 \\ -0.0001 & 25.1789 & -6.1363 \end{bmatrix} \begin{bmatrix} 0.202607 \\ -0.0397 \\ -0.1629 \end{bmatrix} = \begin{bmatrix} 1.2540 \\ -0.0001 \end{bmatrix}$$

$$\Delta_3^-(y_3-\mu_3) = \begin{bmatrix} 25.1789 & -0.0001 & -6.1363 \\ -0.0015 & 1.2540 & -6.1378 \end{bmatrix} \begin{bmatrix} -0.0397 \\ 0.202607 \\ -0.1629 \end{bmatrix} = \begin{bmatrix} -0.0001 \\ 1.2540 \end{bmatrix}$$

The pseudo response variables are

$$\tilde{y} = \Delta^-(y-\mu)+\eta = \begin{bmatrix} -2.6762 \\ -2.6762 \\ 1.2540 \\ -0.0001 \\ -0.0001 \\ 1.2540 \end{bmatrix} + \begin{bmatrix} -0.1764697 \\ -0.1764697 \\ 1.5881898 \\ -1.4117202 \\ -1.4117202 \\ 1.5881898 \end{bmatrix} = \begin{bmatrix} -2.852689 \\ -2.852689 \\ 2.842184 \\ -1.411797 \\ -1.411797 \\ 2.842184 \end{bmatrix}$$

The residual covariance structure is

$$R = \begin{bmatrix} (\Delta_1^T V_1^- \Delta_1)^{-1} & 0 & 0 \\ 0 & (\Delta_2^T V_2^- \Delta_2)^{-1} & 0 \\ 0 & 0 & (\Delta_3^T V_3^- \Delta_3)^{-1} \end{bmatrix}$$

and the actual values of $R$ are

$$R = \begin{bmatrix} 5.869031 & 2.676134 & 0 & 0 & 0 & 0 \\ 2.676134 & 5.869031 & 0 & 0 & 0 & 0 \\ 0 & 0 & 7.391768 & 6.136228 & 0 & 0 \\ 0 & 0 & 6.136228 & 31.31515 & 0 & 0 \\ 0 & 0 & 0 & 0 & 31.315154 & 6.136228 \\ 0 & 0 & 0 & 0 & 6.136228 & 7.391768 \end{bmatrix}$$

The polygenic covariance matrix is

$$\text{var}(\xi) = K \otimes \Sigma_{\xi} = \begin{bmatrix} 1 & 0.5 & 0 \\ 0.5 & 1 & 0.25 \\ 0 & 0.25 & 1 \end{bmatrix} \otimes \begin{bmatrix} 0.75 & 0 \\ 0 & 0.75 \end{bmatrix} = \begin{bmatrix} 0.75 & 0 & 0.375 & 0 & 0 & 0 \\ 0 & 0.75 & 0 & 0.375 & 0 & 0 \\ 0.375 & 0 & 0.75 & 0 & 0.185 & 0 \\ 0 & 0.375 & 0 & 0.75 & 0 & 0.185 \\ 0 & 0 & 0.185 & 0 & 0.75 & 0 \\ 0 & 0 & 0 & 0.185 & 0 & 0.75 \end{bmatrix}$$

The variance of the pseudo response is

$$\text{var}(\tilde{y}) = K \otimes \Sigma_{\xi} + R = \begin{bmatrix} 6.619031 & 2.676134 & 0.375 & 0 & 0 & 0 \\ 2.676134 & 6.619031 & 0 & 0.375 & 0 & 0 \\ 0.375 & 0 & 8.141768 & 6.136228 & 0.185 & 0 \\ 0 & 0.375 & 6.136228 & 32.06515 & 0 & 0.185 \\ 0 & 0 & 0.185 & 0 & 32.06515 & 6.136228 \\ 0 & 0 & 0 & 0.185 & 6.136228 & 8.141768 \end{bmatrix}$$

### Supplementary Note 3: Mathematical derivations for PSR-SD

For ordinal traits, we accelerate PSR using spectral decomposition to reduce the computational load for linear mixed models. We denote the method as PSR-SD (pseudo response spectral decomposition). However, since the residual covariance matrix $R$ is a block diagonal matrix, we need additional steps beyond eigen-decomposition. First, we perform Cholesky decomposition of the residual covariance structure as

$$R^{-1} = (R^{-\frac{1}{2}})^T R^{-\frac{1}{2}} = H^T H \tag{8}$$

where $H = R^{-\frac{1}{2}}$ is an upper triangular matrix of the Cholesky decomposition of the inverse of matrix $R$. We pre-multiply every term in the linear mixed model by $H^T$, which leads to

$$H^T \tilde{y} = H^T A\alpha + H^T G\gamma + H^T Q\xi + H^T \varepsilon \tag{9}$$

The variance of the transformed response variable becomes

$$\text{var}(H^T \tilde{y}) = H^T QKQ^T H\sigma_\xi^2 + I \tag{10}$$

In the second step, we perform eigen decomposition for the new kinship matrix.

$$H^T QKQ^T H = UDU^T \tag{11}$$

We then pre-multiply all terms in Equation (9) by $U^T$, leading to

$$U^T H^T \tilde{y} = U^T H^T A\alpha + U^T H^T G\gamma + U^T H^T Q\xi + U^T H^T \varepsilon \tag{12}$$

The variance of the transformed response variable is

$$\text{var}(U^T H^T \tilde{y}) = D\sigma_\xi^2 + I \tag{13}$$

which is diagonal. The inverse of the diagonalized transformed variance matrix is

$$V^{*-1} = (D\sigma_\xi^2 + I)^{-1} \tag{14}$$

whose element is $1/(d_j\sigma_\xi^2 + 1)$ for $j = 1, \cdots, n$. The determinant of matrix $V^*$

$$\text{Log}\left[\det(V^*)\right] = \sum_{j=1}^{n} \log(d_j\sigma_\xi^2 + 1) \tag{15}$$

Therefore, both the inverse and the log determinant of the covariance matrix can be computed directly from the diagonal elements. This greatly reduces the cost of the marker specific REML update of $\sigma_\xi^2$. However, PSR-SD cannot be used for nominal traits because individual specific residual matrices $R_j$ prevent $H = R^{-\frac{1}{2}}$ from taking a Kronecker product form. Consequently, $H$ cannot be moved inside $K \otimes \Sigma_\xi$ to perform an eigen decomposition on a transformed kinship matrix as done for the ordinal traits.

### Supplementary Note 4: Mathematical derivations for the score test

The score test evaluates marker association using parameters estimated only from the null model, completely bypassing per-marker re-estimation of the pseudo-response, residual covariance, and polygenic variance components. Under the null model, we obtain the pseudo-response, residual covariance matrix, and polygenic variance component. The marginal covariance matrix under the null model is

$$V = QKQ^T\hat{\sigma}_{\xi}^2 + R \tag{16}$$

To remove the nuisance fixed effects ($\alpha$), we define the annihilator matrix under the null model by

$$P = V^{-1} - V^{-1}A(A^TV^{-1}A)^{-1}A^TV^{-1} \tag{17}$$

Pre-multiplying all terms in the ordinal model by matrix $P$ leads to

$$P\tilde{y} = PG\gamma + PQ\xi + P\varepsilon \tag{18}$$

The expectation of the new model is $\mathrm{E}(P\tilde{y}) = PG\gamma$ and the variance is

$$\mathrm{var}(P\tilde{y}) = P(QKQ^T\sigma_{\xi}^2 + R)P = PVP = P \tag{19}$$

The log likelihood function for the $P$ transformed model is

$$L(\gamma_k) = -\frac{1}{2}\log|P| - \frac{1}{2}(P\tilde{y} - PG\gamma)^T P^{-1}(P\tilde{y} - PG\gamma) = -\frac{1}{2}\log|P| - \frac{1}{2}(\tilde{y} - G\gamma)^T P(\tilde{y} - G\gamma) \tag{20}$$

The partial derivative of the likelihood function with respect to the marker effect is

$$\frac{\partial}{\partial\gamma}L(\gamma) = G^TP\tilde{y} - G^TPG\gamma \tag{21}$$

Under the null model $H_0: \gamma_k = 0$, the score of the marker is

$$S(0) = G^TP\tilde{y} \tag{22}$$

The information matrix is

$$I(0) = -\frac{\partial^2}{\partial\gamma^2}L(\gamma) = G^TPG \tag{23}$$

The score test is

$$\mathrm{Score} = S^T(0)I^{-1}(0)S(0) = \tilde{y}^TPG(G^TPG)^{-1}G^TP\tilde{y} \tag{24}$$

Under the null hypothesis, the score test follows a Chi-square distribution with $q = 1$ degree of freedom for ordinal traits and $q = C - 1$ for nominal traits. The score test is equivalent to the Wald test in Equation (22) in the main text computed from the null-model pseudo-response and null-model covariance structure. However, the interpretation is different. If viewed as a Wald test, it is an approximation because the marker effect and its variance are computed using quantities fixed from the null model rather than re-estimated under the marker-specific model. In contrast, the score test is not an approximation in this sense, because it is defined by evaluating the first derivative and the information of the likelihood at the null hypothesis.

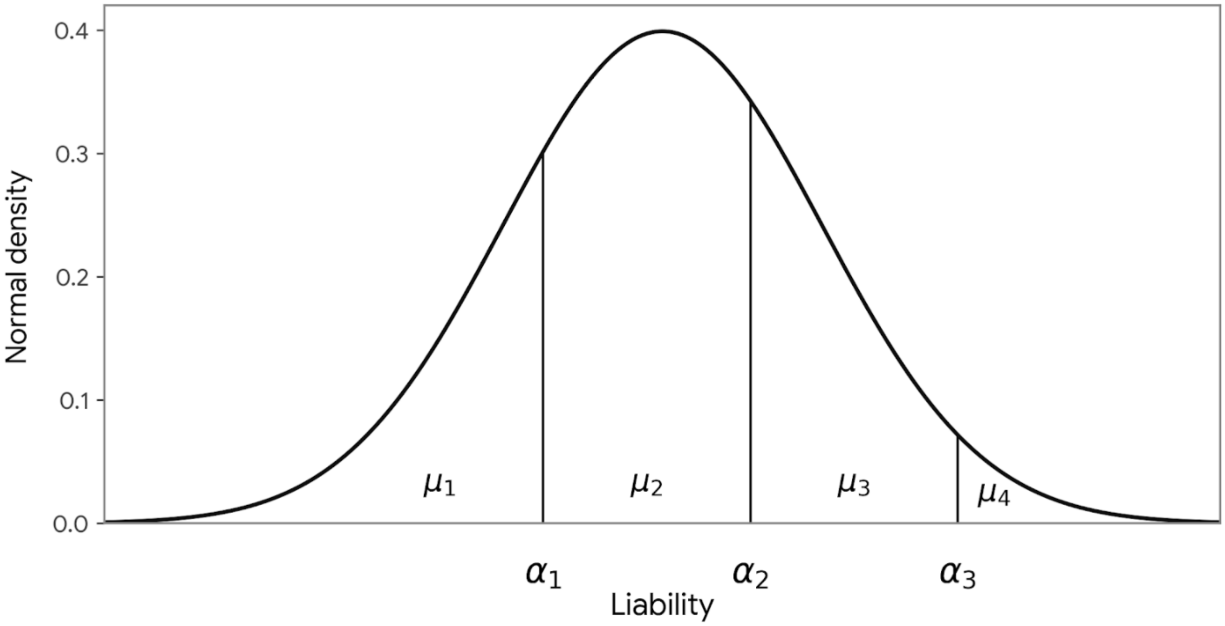


**Supplementary Fig. 1** The threshold model for ordinal data analysis. The normal distribution along the continuous liability scale is cut into four parts (categories) by three thresholds. The expectation of each ordered category is represented by the area cut by the thresholds. Note that this figure describes the null model. In the alternative model, $\alpha_k$ should be replaced by $\eta_{jk}$ which is individual specific.

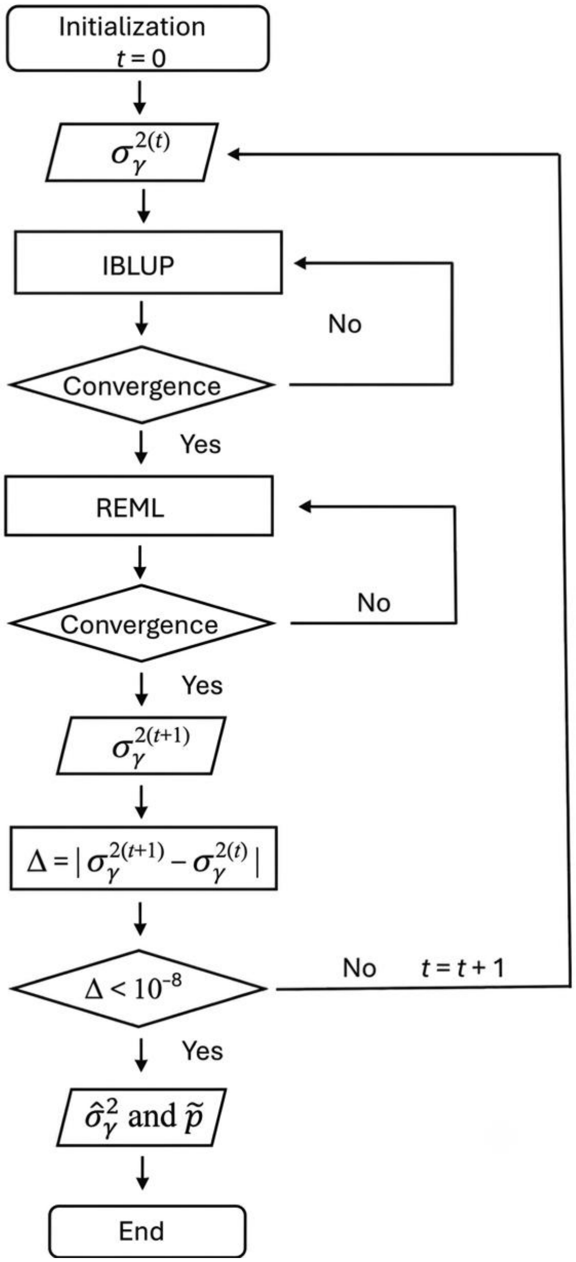


**Supplementary Fig. 2** Flowchart of the doubly iterative algorithm for generalized linear mixed models.

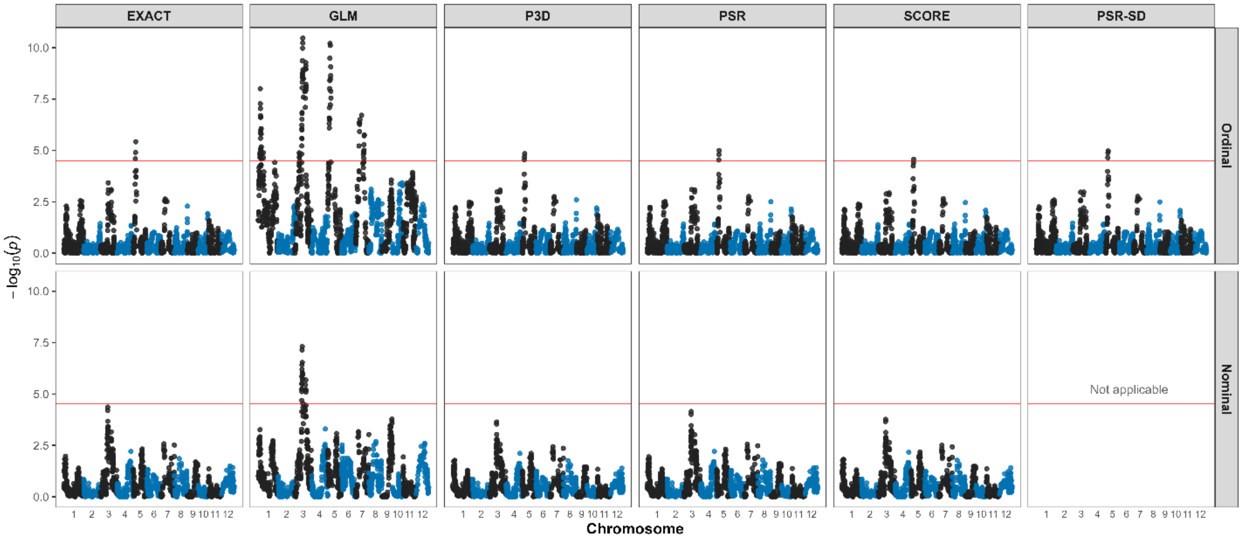


**Supplementary Fig. 3** Genome-wide association profiles of all methods (exact and approximate methods). Manhattan plots show marker-level association signals for ordinal and nominal traits across chromosomes. The y-axis represents $-\log_{10}(p)$, and the red horizontal line indicates the significance threshold. PSR-SD was evaluated only for ordinal traits and is therefore marked as not applicable for nominal traits.
